# An open-source, low-cost instrument for real-time impedance-based cell migration assays

**DOI:** 10.64898/2026.12.18.775311

**Authors:** G.V.R. Rabelo, R. Takaya, W. Fontes

**Affiliations:** Laboratory of Protein Chemistry and Biochemistry, Department of Cell Biology, University of Brasilia, Brazil

**Keywords:** neutrophils, RTCA, CIM-Plate, DIY, do-it-yourself, cell migration

## Abstract

Commercial real-time cell analysis (RTCA) instruments enable continuous, label-free monitoring of cell migration through electrical impedance measurements, but their high cost and proprietary designs limit accessibility and customization. Here, we describe Homemade RTCA DP, an open-source, low-cost instrument designed for impedance-based cell migration assays using 16-well CIM-Plates. The system integrates a custom PCB, a 3D-printed plate holder, microcontroller firmware, and desktop software for automated measurement scheduling, data acquisition, and live visualization. The estimated hardware fabrication cost is US$98.67. Mechanical designs, electronic schematics, PCB layouts, firmware, and software source code are made available under open licenses to facilitate full reproduction, modification, and further development. Validation tests were performed using human neutrophil migration assays with fMLP as a chemoattractant and compared with a commercial xCELLigence RTCA DP system. Both instruments detected the expected migration responses and distinguished stimulated from unstimulated conditions, although the homemade device exhibited greater measurement variability. This platform provides an accessible foundation for impedance-based cell migration studies, instrumentation teaching, and further development of open scientific hardware.

**Specifications table:** 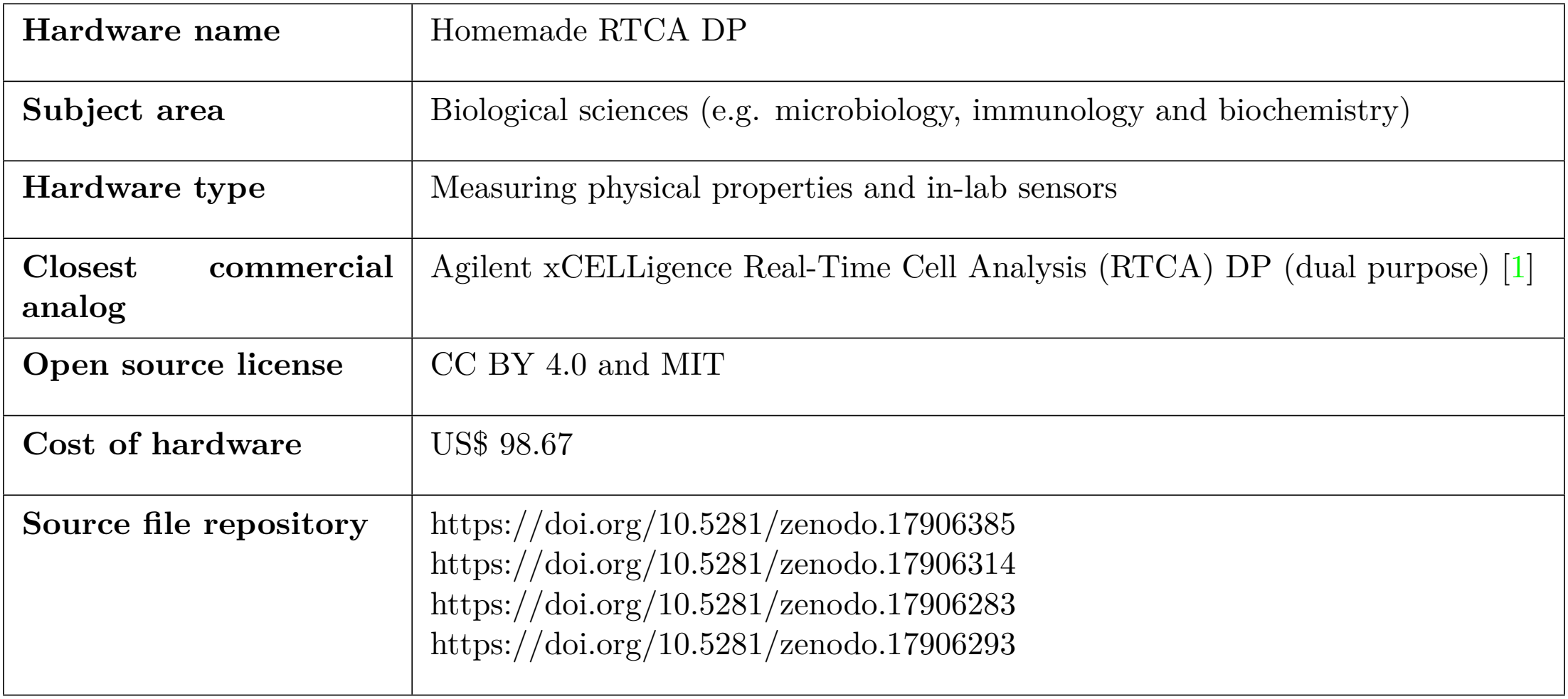

## 1. Hardware in context

The hardware developed in this work is a low-cost, fully customizable alternative to commercial Real-Time Cell Analysis (RTCA) dual purpose (DP) systems used to monitor cell migration by measuring electrical impedance. Although commercial platforms provide high precision, they are expensive, proprietary, and require dedicated maintenance, limiting their adoption in many laboratories and under customized conditions. In contrast, our device employs widely available electronic components and an open, modifiable design that can be assembled for a fraction of the cost of RTCA DP systems and can be adjusted to fit specific demands.

Despite its simplicity, the system produces migration curves with response profiles similar to those obtained with commercial RTCA DP systems, demonstrating that reliable impedance-based measurements do not require high-cost infrastructure. Its ease of assembly and operation allows implementation even in laboratories with limited resources, including academic, teaching, or field-based environments.

## 2. Hardware Description

The CIM-Plate 16 is a 16-well disposable cell culture plate, in which each well is made up of two chambers—a top chamber and a bottom chamber—separated by a porous membrane. The lower surface of this membrane is covered by a gold microelectrode that records impedance changes as cells traverse the membrane and adhere to these electrodes [2].

Over time, the impedance of each well changes as cells adhere to the electrodes. The *Cell Index* (CI) is a metric that quantifies this impedance variation throughout the experiment and therefore reflects the migratory activity of the cells seeded in the assay.

The hardware proposed here measures an estimate of the magnitude of electrical impedance at a fixed excitation frequency of approximately 10 kHz. A sinusoidal voltage is applied to a measurement circuit consisting of a selected CIM-Plate well connected in series with a reference resistor of 100 Ω, as illustrated in Figure 1.

**Figure 1:**
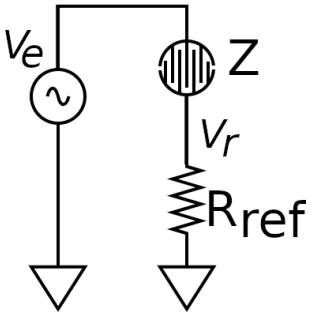
Basic circuit for impedance measurement.

The applied voltage (*V*_*e*_) and the voltage across the reference resistor (*V*_*r*_) are used to determine the voltage across the selected well (*V*_*e*_ − *V*_*r*_). The signals are amplified, filtered, and converted to DC levels proportional to their root-mean-square (RMS) amplitudes using an AD736 RMS-to-DC converter. These signals are digitized by the PIC18F4550 microcontroller and transmitted to the computer through a USB connection. Multiple readings are acquired for each well, and the processed voltage values are used to calculate the uncalibrated impedance magnitude according to:

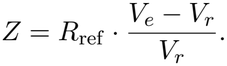

Because the system measures RMS voltage amplitudes without determining the phase difference between voltage and current, it calculates impedance magnitude rather than separately resolving the resistive and reactive components of complex impedance.

To access the electrodes of the CIM-Plate, a 3D-printed holder was designed to hold both the plate and the metal pins that establish electrical contact with the well electrodes. Two different materials were used for printing the enclosure: PLA, which provides the flexibility, strength, and durability required to support the plate; and UV-curable resin, which offers the positional precision needed for the metal pins that interface with the well electrodes.

A simplified schematic of the designed circuit is shown in Fig. 2. A 10 kHz sinusoidal voltage is generated and attenuated so that its amplitude remains in the tens-of-millivolts range. This voltage (*V*_*e*_) is applied to one of the sixteen wells (only four are shown in the figure for simplicity), according to the position of a multiplexer switch. The corresponding voltage *V*_*r*_ then appears across the reference resistor *R*_ref_.

**Figure 2:**
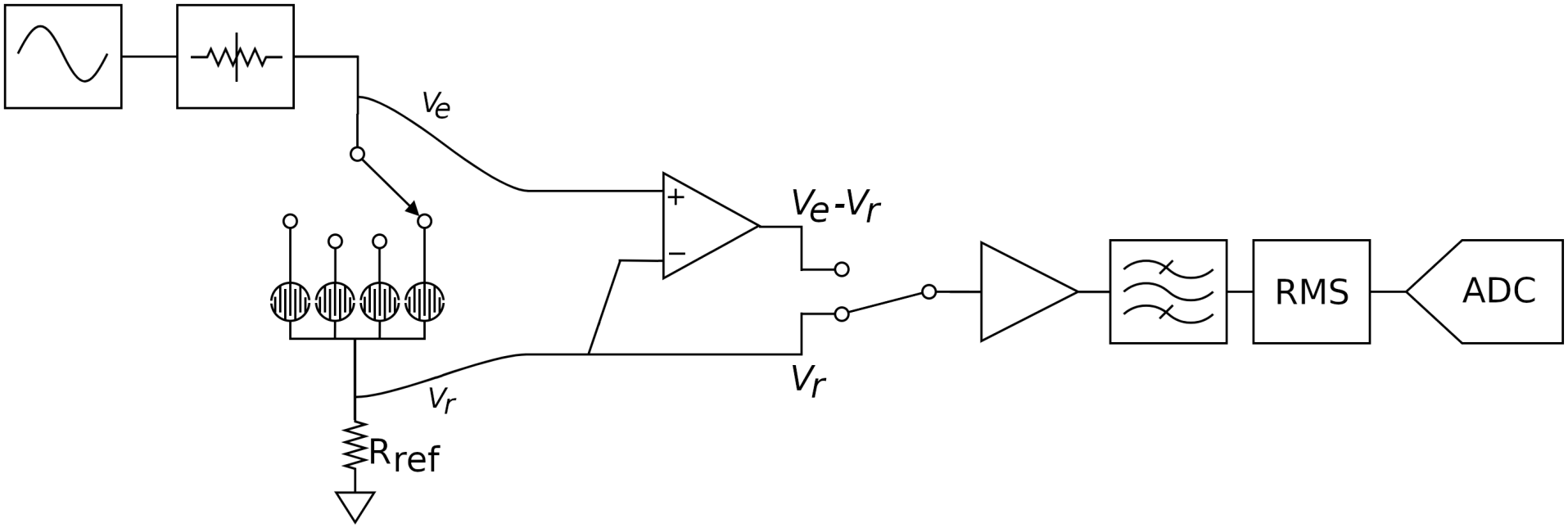
High-level schematic of the hardware; for simplicity, only four wells are shown here instead of sixteen.

**Figure 3:**
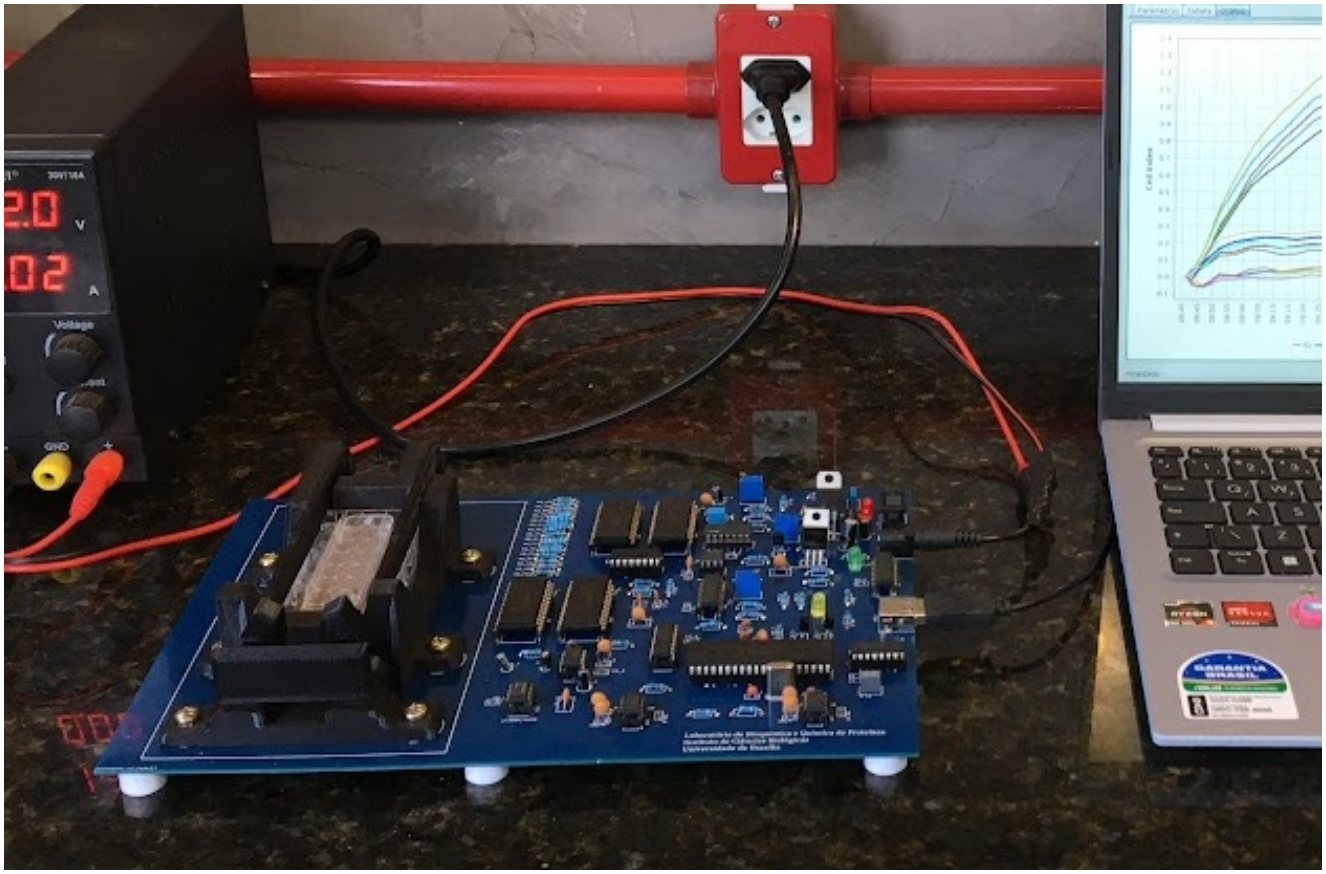
Homemade RTCA DP connected to power supply and computer during impedance acquisition.

**Figure 4:**
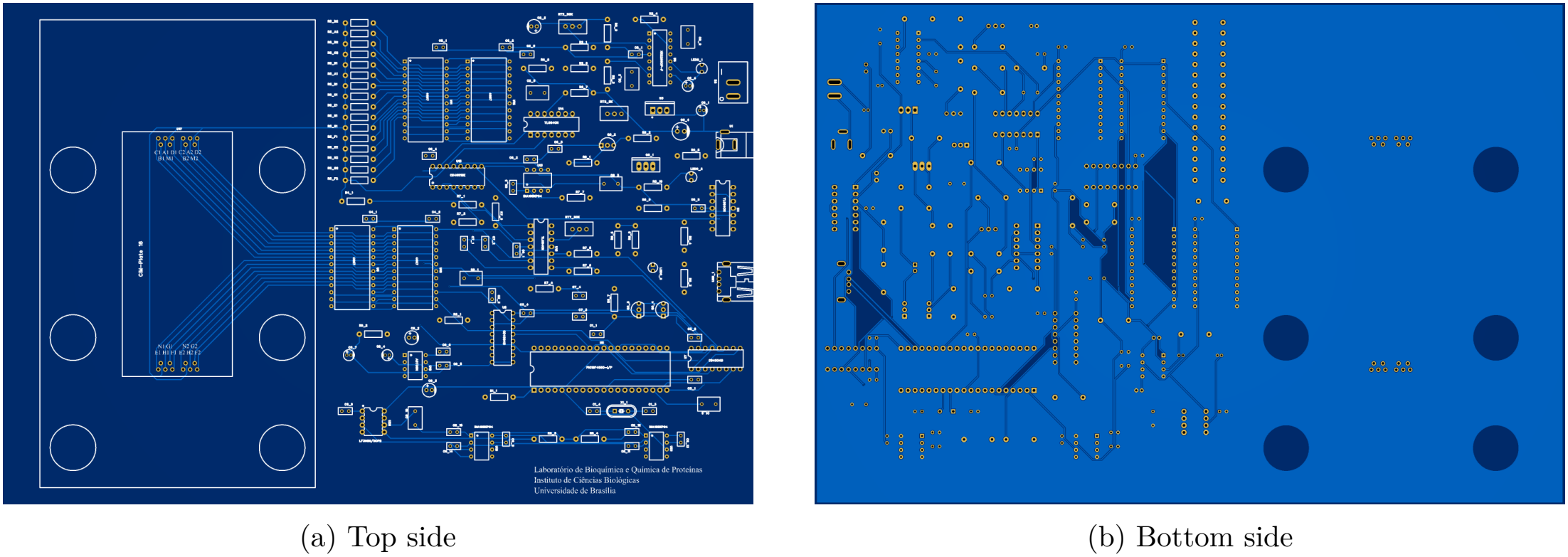
Layout of the Homemade RTCA DP PCB: (a) top side showing component placement and trace routing, (b) bottom side showing solder pads and interconnections.

A second two-position switch selects either *V*_*r*_ or *V*_*e*_−*V*_*r*_. The selected signal is then amplified and filtered. Its root-mean-square (RMS) value is computed and sent to an analog-to-digital converter (ADC). After digitization, both voltages are transmitted to the computer, where the impedance of the selected well is calculated.

The circuit was designed and built using low-cost, widely available components. The sinusoidal voltage generator was implemented with the XR2206 function generator IC. The switching elements were based on the CD4067 and CD4051 multiplexer/demultiplexer ICs. Signal amplification and filtering were performed using TL084 operational amplifiers. For the RMS stage, an AD736 RMS-to-DC converter IC was employed. Arithmetic and instrumentation tasks were handled using the precision instrumentation amplifier INA105.

Control of these ICs, analog-to-digital conversion, and USB communication were carried out by a PIC18F4550 microcontroller programmed for this purpose. All components use through-hole technology, supporting the do-it-yourself (DIY) paradigm. On the computer side, a user-friendly software application was developed to store assay data and present it graphically to the user.

Because the circuit operates in the tens-of-millivolts range, it is susceptible to noise generated by various sources. In addition, component parameters are sensitive to temperature variations and aging. For these reasons, the circuit must be calibrated frequently. Since the system temperature may change during an assay, the calibration procedure was designed to be executed immediately before each reading cycle of the wells.

For calibration, the multiplexer that selects the wells (see Fig. 2) can also switch to known resistor values (not shown in the figure for simplicity). Eight reference resistances, ranging from 68 to 130 Ω, are measured, and a piecewise linear calibration function is constructed from their nominal and measured values. This function is then applied to the impedance measurements obtained from the CIM-Plate wells, correcting systematic deviations and yielding values that more accurately reflect the true impedance. For measurements outside the calibration range, the correction is obtained by linear extrapolation from the nearest two calibration points.

## 3. Design files summary

| **Design filename** | **File type** | **Open source license** | **Location of the file** |
|---|---|---|---|
| case_actr.FCStd | FreeCAD File | CC BY 4.0 | https://doi.org/10.5281/zenodo.17906385 |
| SCH_ACTR3.json | EasyEDA [3] Schematics | CC BY 4.0 | https://doi.org/10.5281/zenodo.17906314 |
| PCB_ACTR3.json | EasyEDA PCB | CC BY 4.0 | https://doi.org/10.5281/zenodo.17906314 |
| actr3_desktop-1.1.0.zip | Zip file containing the Java project | MIT | https://doi.org/10.5281/zenodo.17906283 |
| actr3_pic-1.0.0.zip | Zip file containing the PIC project written in C | MIT | https://doi.org/10.5281/zenodo.17906293 |

The file case_actr.FCStd contains the 3D CAD model of the enclosure designed to securely accommodate the CIM-Plate 16. This model defines the geometry, structural features, and mounting interface required to position the plate correctly on the PCB.

The file SCH_ACTR3.json is a schematics file that contains the logic and circuitry for calculating the impedance of each well in the CIM-Plate 16.

The file PCB_ACTR3.json is the EasyEDA PCB design that defines the complete layout of the printed circuit board used in the Homemade RTCA DP hardware. It contains the routing, footprints, copper layers, and all board-level specifications required for fabrication.

The file actr3_desktop-1.1.0.zip contains the full Java project developed in NetBeans, which can be rebuilt if needed. Alternatively, users may run the pre-compiled executable ACTR3.jar included in the package, allowing the software to be used without recompilation.

The file actr3_pic-1.0.0.zip contains the complete firmware project intended for deployment on the PIC microcontroller. Users may alternatively utilize the provided pre-compiled HEX file included in the package, enabling immediate programming of the PIC device without the need for rebuilding the project.

## 4. Bill of materials summary

| **Designator** | **Component** | **Number** | **Cost per unit** | **Total cost** |
|---|---|---|---|---|
| R0_1, R0_10, R0_11, R0_2, R0_3, R0_4, R0_5, R0_6, R0_7, R0_8, R0_9, R1_1, R2_1, R2_2, R2_3, R2_4, R2_6, R2_7, R2_8, R4_1, R5_A1, R5_A2, R5_B1, R5_B2, R5_C1, R5_C2, R5_D1, R5_D2, R5_E1, R5_E2, R5_F1, R5_F2, R5_G1, R5_G2, R5_H1, R5_H2, R7_1, R7_2, R7_3, R7_4, R7_5, R7_6, R7_7, R9_1, R9_2, R9_3, R9_4 | Axial resistor (1%) | 47 | \$0.05 | \$2.35 |
| C0_3, C0_5, C1_1, C1_3, C1_4, C2_1, C2_3, C2_6, C3_1, C3_2, C3_3, C3_4, C4_1, C4_2, C5_1, C5_2, C6_1, C6_2, C6_3, C6_4, C6_5, C7_1, C7_2, C7_3, C7_4, C9_1, C9_5, C9_6, C9_8, C9_9, C9_10, C9_11, C9_12, C9_13, C9_14, C9_15 | Ceramic capacitor | 36 | \$0.10 | \$3.60 |
| C0_1, C0_4, C2_2, C2_4, C9_2, C9_3, C9_4, C9_7 | Electrolytic capacitor | 8 | \$0.15 | \$1.20 |
| C0_2, C1_2, C2_5 | Polyester capacitor | 3 | \$0.20 | \$0.60 |
| U18 | AD736N | 1 | \$15.00 | \$15.00 |
| U15 | CD4051BE | 1 | \$0.60 | \$0.60 |
| U9, U10, U11, U12 | CD4067BE | 4 | \$5.00 | \$20.00 |
| U7, U8 | CD4504BE | 2 | \$0.50 | \$1.00 |
| U13, U19, U21 | INA105KP | 3 | \$8.00 | \$24.00 |
| LED0_1, LED0_2, LED0_3 | Led TH 3 mm | 3 | \$0.05 | \$0.15 |
| U20 | LF398N | 1 | \$2.00 | \$2.00 |
| U3 | LM7805T | 1 | \$0.20 | \$0.20 |
| Q0_2, Q0_3, Q0_4 | 2N3904 | 3 | \$0.05 | \$0.15 |
| U5 | PIC18F4550-I/P | 1 | \$6.00 | \$6.00 |
| Q0_1 | IRF9540 | 1 | \$1.50 | \$1.50 |
| U1 | Power-jack J-4 | 1 | \$0.05 | \$0.05 |
| X1_1 | Quartz crystal oscillator 4MHz | 1 | \$0.20 | \$0.20 |
| U2 | CN-KCD11 | 1 | \$0.05 | \$0.05 |
| U4, U14, U16 | TL084CN | 3 | \$0.80 | \$2.40 |
| RT2_5K, RT2_50K, RT7_50K | Trimpot Bourns Style | 3 | \$0.20 | \$0.60 |
| USB_1 | U-USBAR04P-F001_C3025487 | 1 | \$0.60 | \$0.60 |
| U6 | XR2206CP | 1 | \$2.00 | \$2.00 |
| – | 3D printing resin (1000g) | 20g | \$16.00 | \$0.32 |
| – | 3D printing PLA (1000g) | 100g | \$13.00 | \$1.30 |
| – | Pogo pin (GA20-12530-0919) | 20 | \$0.15 | \$3.00 |
| – | V-Spring coil | 2 | \$0.40 | \$0.80 |
| – | PCB manufacturing | 1 | \$9.00 | \$9.00 |

The total cost amounted to US$98.67. The electronic components listed are widely available and can be purchased from online retailers such as Digi-Key [4], Mouser [5], or Amazon [6]. The acquired pogo pin is a Single Pin Vertical type, Through-Hole PCB, GA20 Series, sold by RTLECS Engineering Solutions Store on AliExpress [7]. The V-spring was purchased from Yu An Fastener on AliExpress. PLA filament and resins for 3D printing can be obtained from retailers such as Amazon or eBay [8]. The PCB was fabricated by JLCPCB [9], which collaborates with EasyEDA for design and production services. The costs of both the CIM-Plate and the 12 V power supply were not included in this evaluation.

## 5. Build instructions

### 5.1 PCB

The JSON design files (PCB_ACTR3.json and SCH_ACTR3.json) can be compressed into a single ZIP archive and imported into the free version of EasyEDA PRO. EasyEDA PRO allows users to either order PCB fabrication directly through the platform or export the corresponding Gerber files, enabling the user to select an external PCB manufacturer of their choice.

### 5.2 Plate holder

Figure 5 shows the 3D model of the plate holder. The purple body serves as the main structural body of the assembly. The rods (gray) secure the CIM-Plate 16 and are kept parallel by the spacer (yellow). The rods are mechanically secured by the orange locks, inside which small springs are housed to maintain tension, while the lock support (blue) presses against them, preventing the spring force from pushing the locks outward. Finally, the pogo pin guide (green) aligns and directs the pogo pins, ensuring proper positioning and electrical contact.

**Figure 5:**
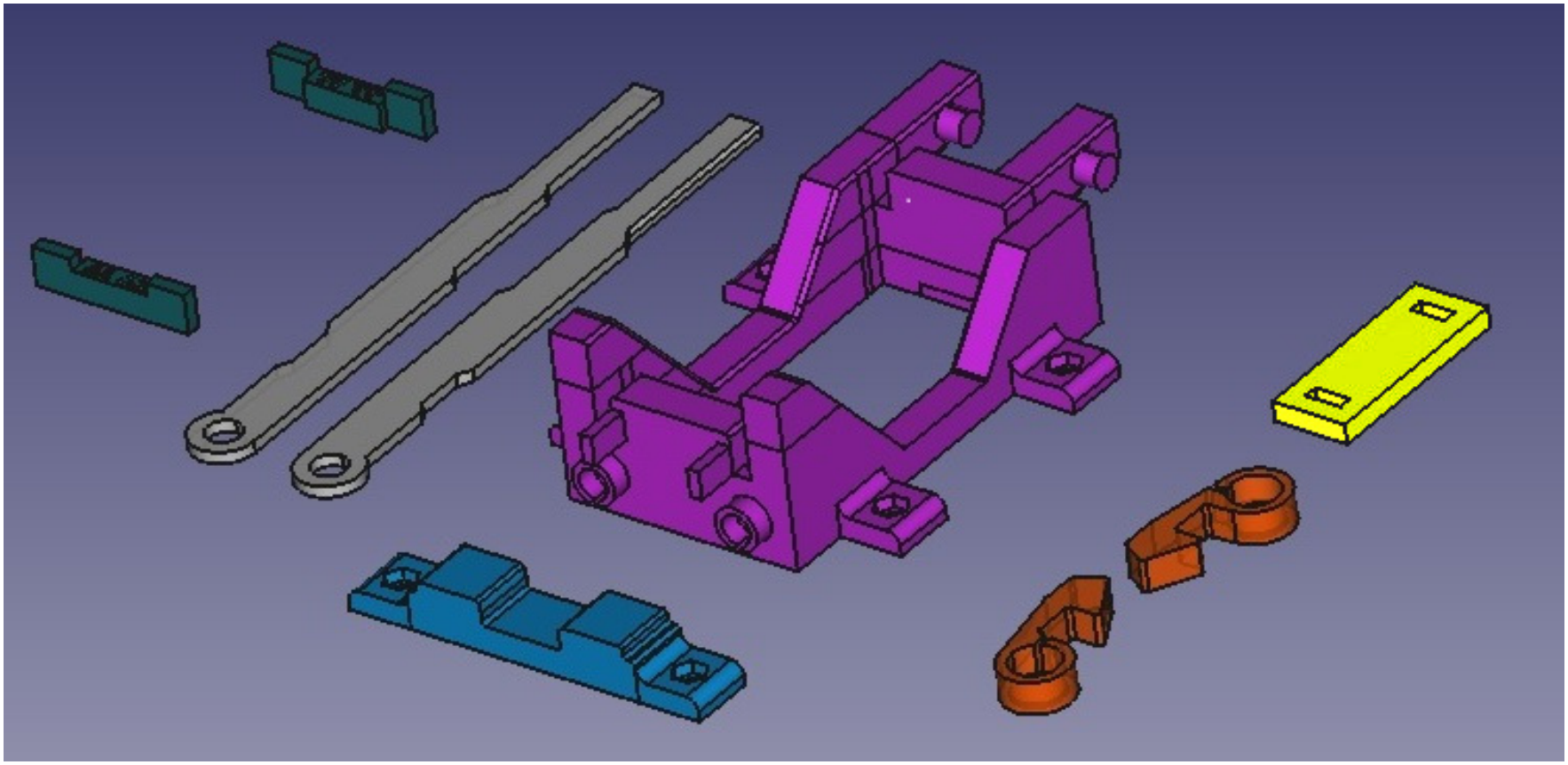
FreeCAD 3D model of the CIM-Plate holder.

Pogo pins are spring-loaded electrical contacts that establish the connection between the CIM-Plate 16 electrodes and the measurement circuitry. Their compliant architecture compensates for minor misalignments and surface height differences, ensuring stable conduction and consistent pressure against the gold microelectrodes during impedance acquisition. The technical specifications of the pogo pin are shown in Figure 6.

**Figure 6:**
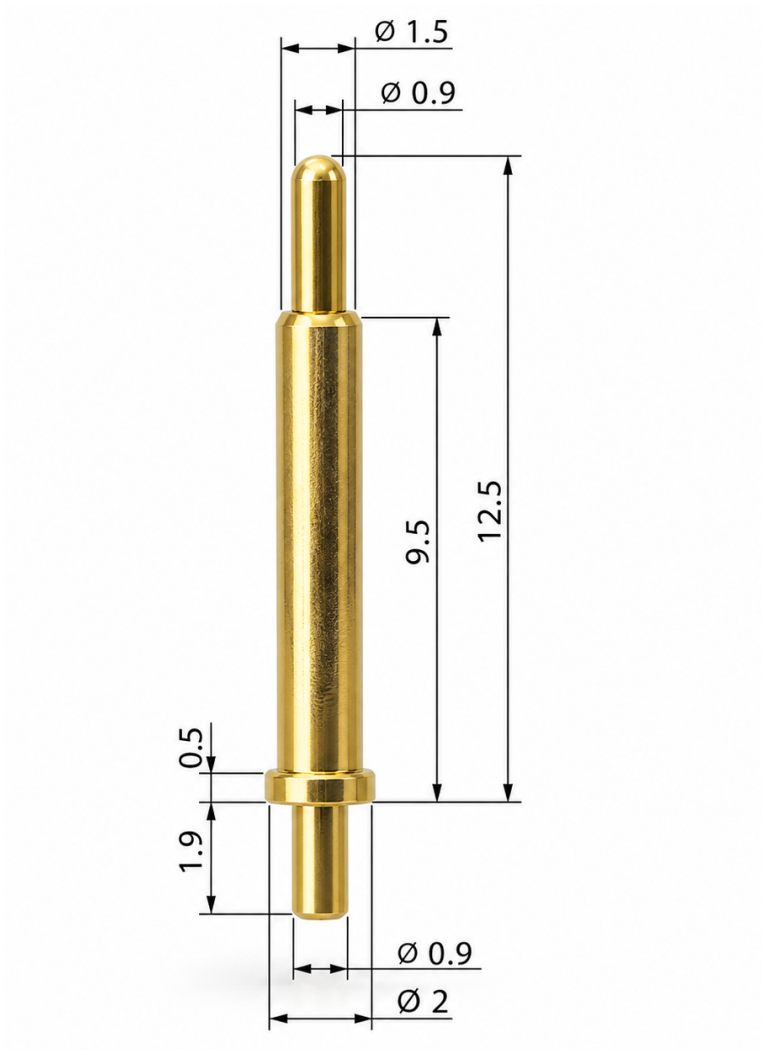
Pogo pin interface for electrode contact. Source: Adapted from AliExpress[7].

The spring coil used in the locking mechanism is a helical torsion spring, consisting of a coiled central body with two straight arms extending in opposite directions. The acquired spring features a 1.0 mm wire diameter, six turns, a 90-degree bend angle, and an outer diameter of 7.0 mm. One arm is accommodated inside a slot within the lock, while the other fits into the main body of the enclosure. In this configuration, the spring remains constantly under tension, generating a restoring force that pushes the lock outward and secures the rods in place. The technical drawing of the spring is shown in Figure 7.

**Figure 7:**
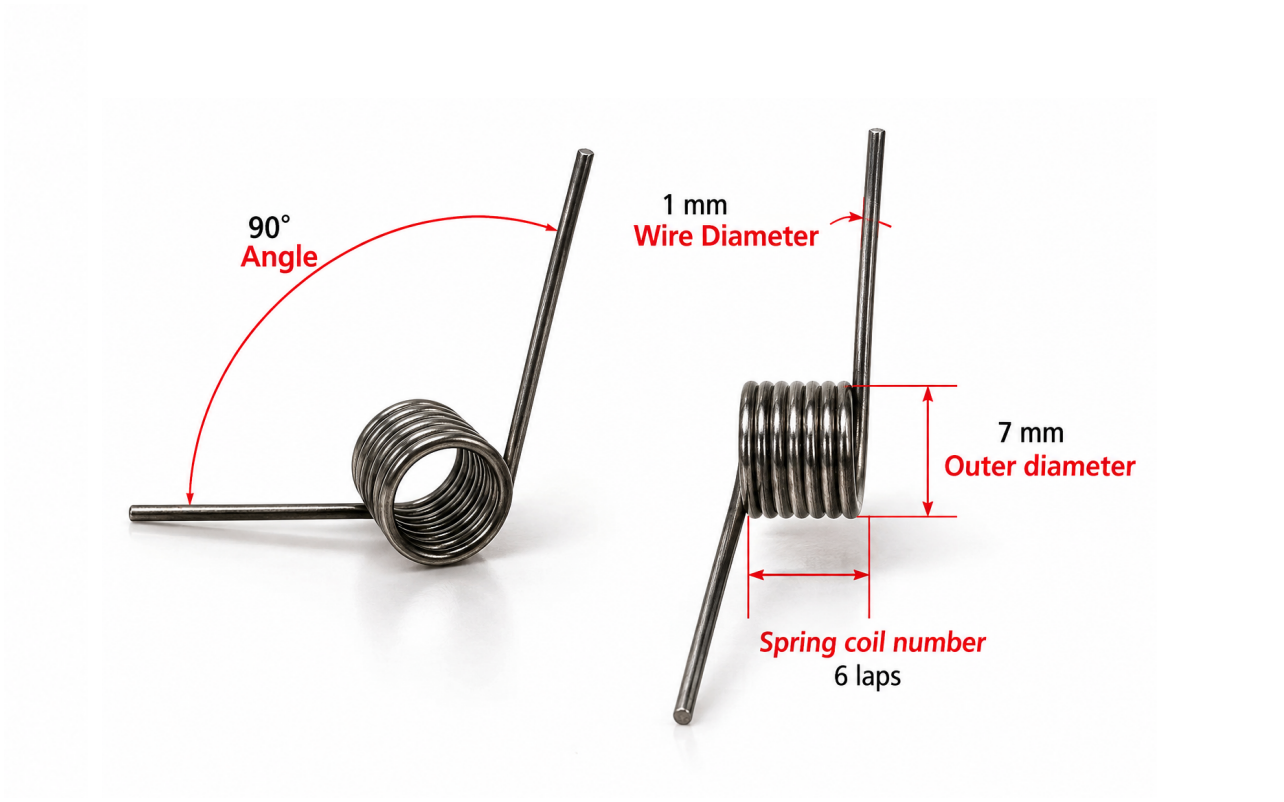
Spring mechanism used in the locking system. Source: Adapted from AliExpress[7].

For manufacturing the plate holder, different additive manufacturing processes and materials were used. Components that required higher dimensional accuracy—specifically the support for the pogo pin guides—were fabricated using UV-curable resin printing, due to the fine resolution and surface quality offered by photopolymerization-based processes. The remaining structural parts were produced in PLA using FDM printing (Figure 8). After fabrication, the pogo pins were inserted into their guides and subsequently soldered to the PCB. The plate holder was assembled onto the PCB using screws. Springs were installed inside the lock mechanism, and the lock support was also secured with screws.

**Figure 8:**
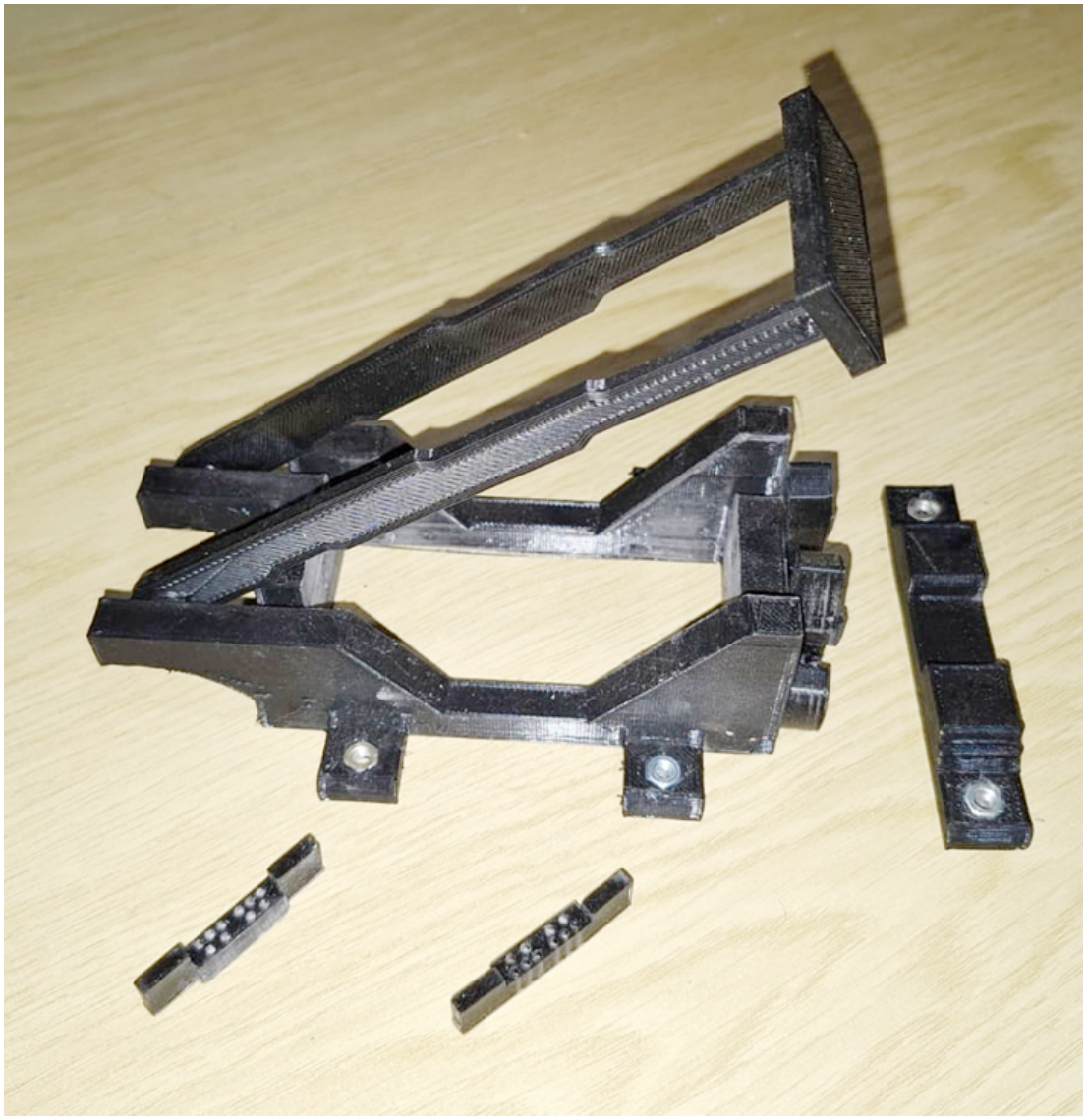
3D-printed components of the CIM-Plate holder assembly.

**Figure 9:**
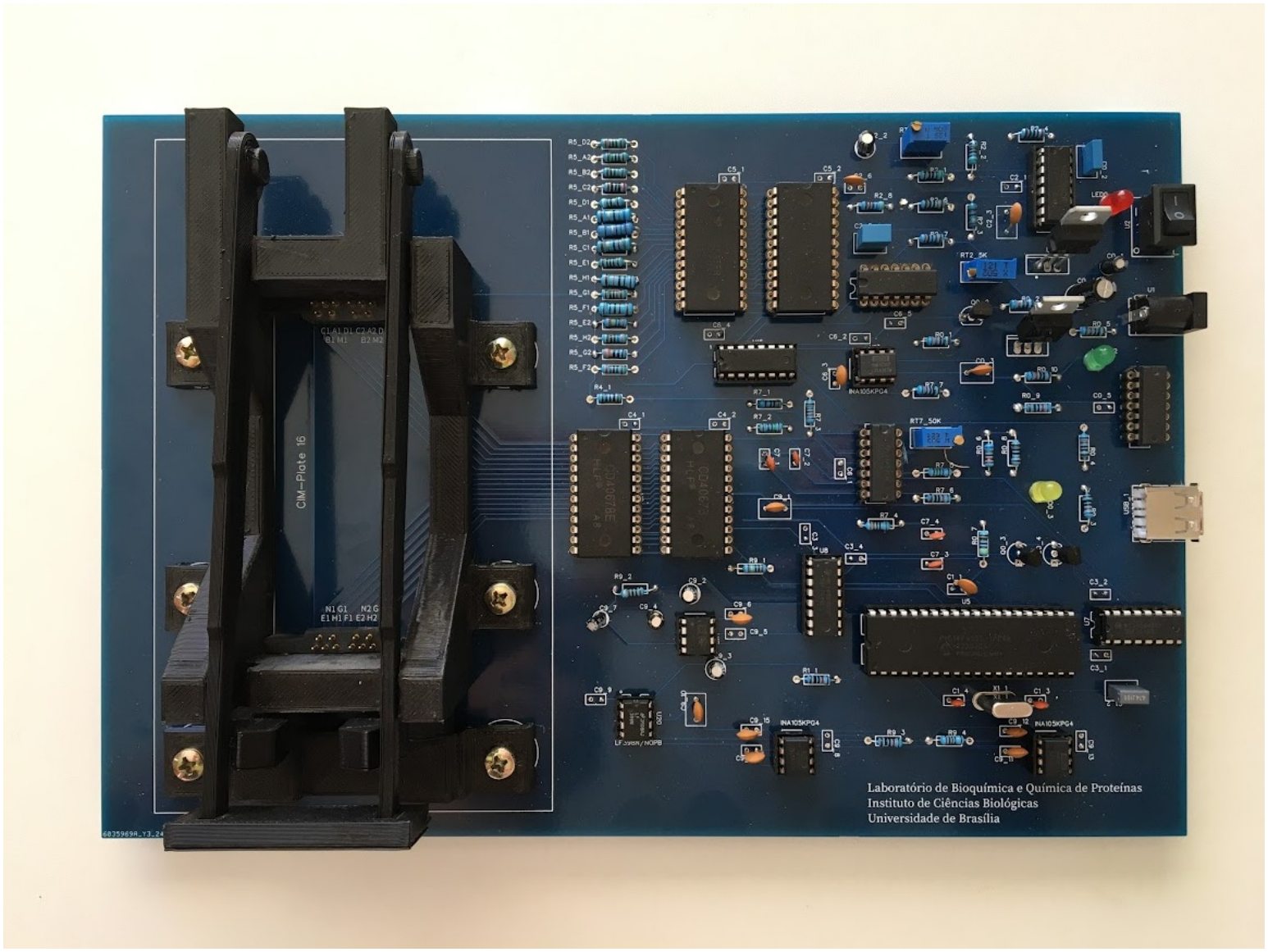
Fully assembled Homemade RTCA DP with integrated PCB and plate holder.

### 5.3 PIC Programming

The PIC18F4550 used in this work was programmed using the Microchip MPLAB X toolchain and a standard ICSP interface. The microcontroller can be programmed either by opening the project in MPLAB X and compiling it or by directly using the pre-compiled production file pic18f4550_ACTR_3.X.production.hex, which contains the final machine code and all required configuration bits. Both approaches produce a valid Intel HEX file suitable for device programming.

To program the microcontroller, the PIC18F4550 was connected to a Microchip programmer through its ICSP signals. MPLAB IPE (Integrated Programming Environment) was used to load the production HEX file and execute the programming and verification sequence. The tool automatically applies the programming voltage, writes program memory and configuration bits, and performs a verification pass to ensure programming integrity.

### 5.4 Desktop Software

The desktop software, developed using NetBeans, an integrated development environment (IDE) for Java, was tested on a Linux operating system running Ubuntu 22.04.4 LTS, with OpenJDK version 19.0.2 installed. The application communicates with the hardware via USB and is recommended to be executed with root privileges to ensure full access to the device interfaces. Example: sudo java -jar ACTR3.jar (Figure 10).

**Figure 10:**
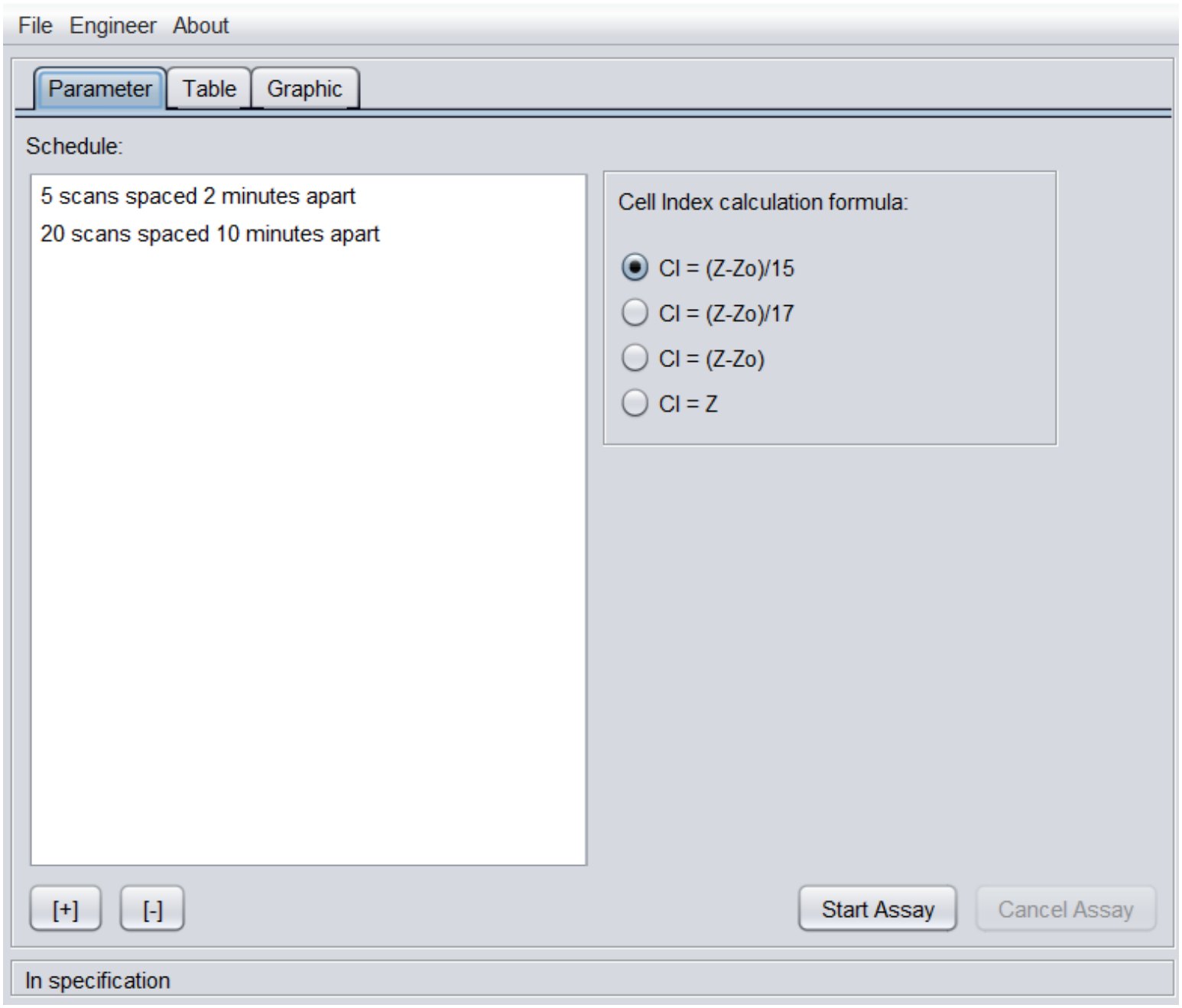
Desktop software interface showing assay scheduling and Cell Index calculation options.

## 6. Operation instructions

To operate the hardware, follow these steps:

1. Connect the device to a 12 V DC power supply.
2. Insert the CIM-Plate 16 into the plate holder and secure it using the locking rod.
3. Turn on the device using the power switch.
4. Connect the USB cable between the hardware and the computer.
5. Execute the software using the following command:

~~~
sudo java -jar ACTR3.jar
~~~
6. In the *File* menu, select *New Assay*.
7. In the *Schedule* section, click the [+] button.
8. Choose the number of scans and the desired periodicity.
9. Repeat the previous steps if additional schedule entries are required.
10. Click *Start Assay* to begin the experiment.

Since there are different formulas described in the literature to calculate the Cell Index (CI), the user may choose among four calculation options:

- CI = (*Z* − *Z*_0_)*/*15 (recommended)
- CI = (*Z* − *Z*_0_)*/*17
- CI = *Z* − *Z*_0_
- CI = *Z*

where *Z*_0_ represents the initial impedance measured individually for each well at the beginning of the assay, and *Z* corresponds to the impedance measured in the same well at any subsequent time point.

The denominators in the first two formulas correspond to the frequency factor used by the xCELLigence RTCA software at 10 kHz, reported as 15 Ω in the manufacturer’s documentation [10] and as a nominal impedance of 17 Ω by Franke et al. [11]. Since the homemade device operates at 10 kHz, the 15 Ω factor is recommended for direct comparison with the commercial system. The latter two were proposed by the authors to address cases in which absolute impedance values are of interest.

During the assay, the user can monitor the progress of the data acquisition through both the Table view and the Graphic view.

The user can also export the results through the File menu by selecting Export Table. The graph image can likewise be saved by right-clicking on it and choosing Save as….

Although the system operates at low voltage (12V DC supply), standard electrical safety procedures should be followed, including avoiding contact with exposed conductors and connectors while the system is powered, and keeping liquids and other conductive materials away from the hardware to prevent short circuits.

## 7. Validation and characterization

To evaluate the performance of the proposed hardware in a biological context, neutrophil migration assays were performed in parallel using both the commercial xCELLigence RTCA DP and the homemade device (Figure 11). Human neutrophils were isolated by Percoll gradient centrifugation and tested under three experimental conditions: blank, negative control, and positive control using N-formylmethionyl-leucyl-phenylalanine (fMLP) as chemoattractant. The blank condition consisted solely of Hanks’ Balanced Salt Solution (HBSS), a buffered saline solution, with 120 *µ*L in the upper chamber and 160 *µ*L in the lower chamber, containing no cells. The negative control consisted of 7.9 *×* 10^5^ cells suspended in 120 *µ*L of HBSS in the upper chamber and 160 *µ*L of HBSS in the lower chamber. Finally, the positive control consisted of 7.9 *×* 10^5^ cells suspended in 120 *µ*L of HBSS in the upper chamber and 160 *µ*L of fMLP solution (100 nmol/L final concentration) in the lower chamber. The impedance of all wells was monitored for three hours. Since the aim was to compare the two instruments rather than to assess inter-individual variability, neutrophils from a single donor were used, and the same cell preparation was distributed across both devices and all conditions, with five technical replicates per condition.

**Figure 11:**
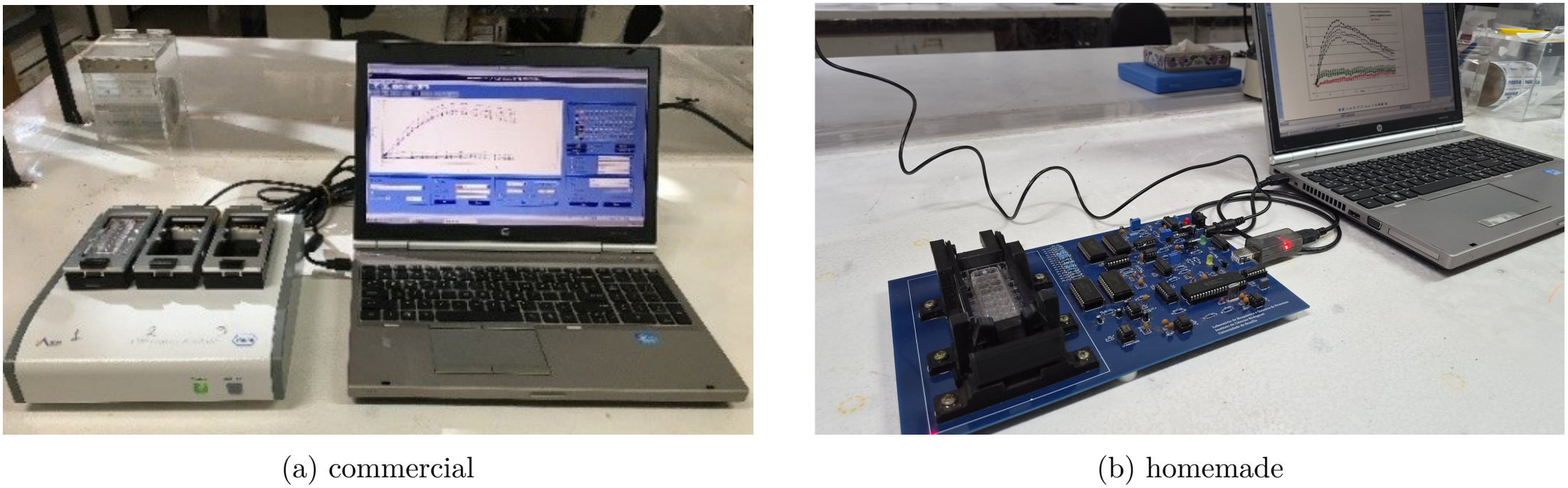
Comparison of RTCA DP systems: (a) commercial unit and (b) homemade unit developed in this work.

Electrical impedance variations were converted to Cell Index (CI) values and plotted as migration curves over time. The homemade system was able to detect neutrophil migration with response profiles similar to those observed in the commercial device, successfully discriminating the three experimental conditions. Areas Under the Curve (AUC) were calculated to assess reproducibility and similarity between platforms. The response trend between devices was consistent across the experimental conditions tested, showing that the open-source hardware can capture impedance-based migration dynamics.

Figure 12 illustrates the comparative results obtained from both devices. The commercial system is shown in panel (a), while the homemade system is shown in panel (b). In both cases, the positive control (fMLP) showed increased migration, the negative control showed reduced migration, and the blank wells maintained minimal signal, validating the capability of the proposed system to monitor real-time cellular dynamics.

**Figure 12:**
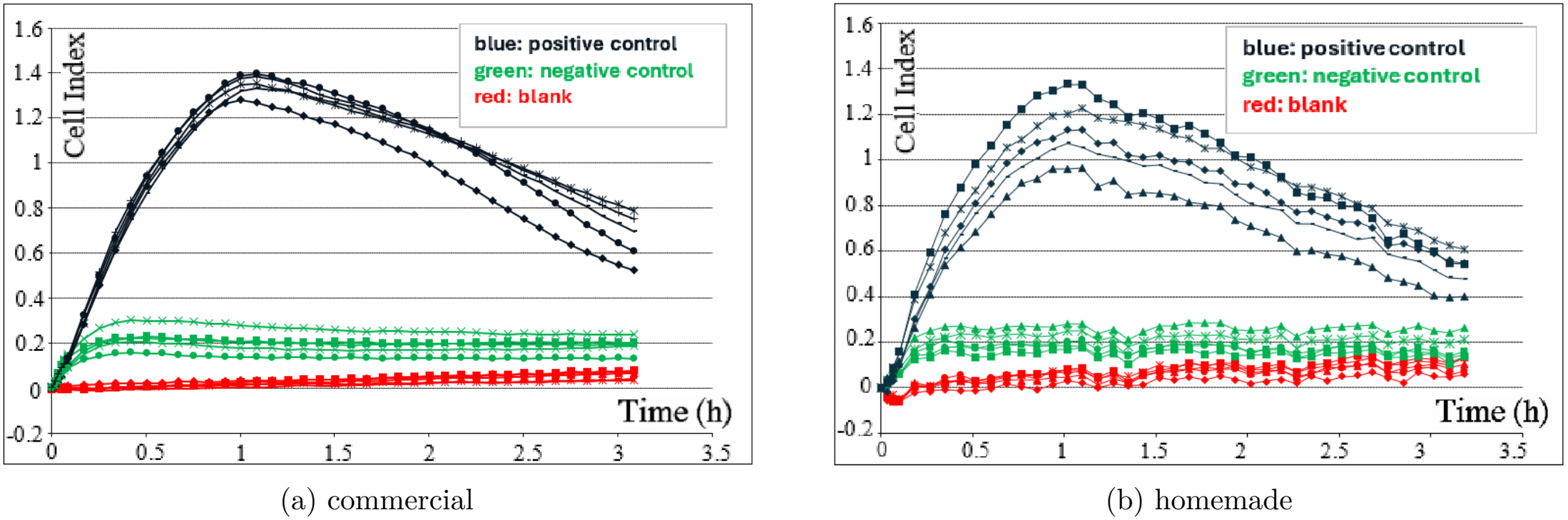
Neutrophil migration curves measured with (a) commercial and (b) homemade RTCA DP systems.

To quantitatively compare the performance of the homemade system with that of the commercial RTCA DP platform, migration curves were integrated and analyzed using the Area Under the Curve (AUC), a scalar metric that summarizes the overall impedance-based response over time. Both devices showed the same qualitative pattern across conditions, with minimal AUC values in blank wells, low values in unstimulated cells, and markedly higher values under fMLP stimulation (Figure 13), although differences in signal magnitude were observed between platforms, as detailed below.

**Figure 13:**
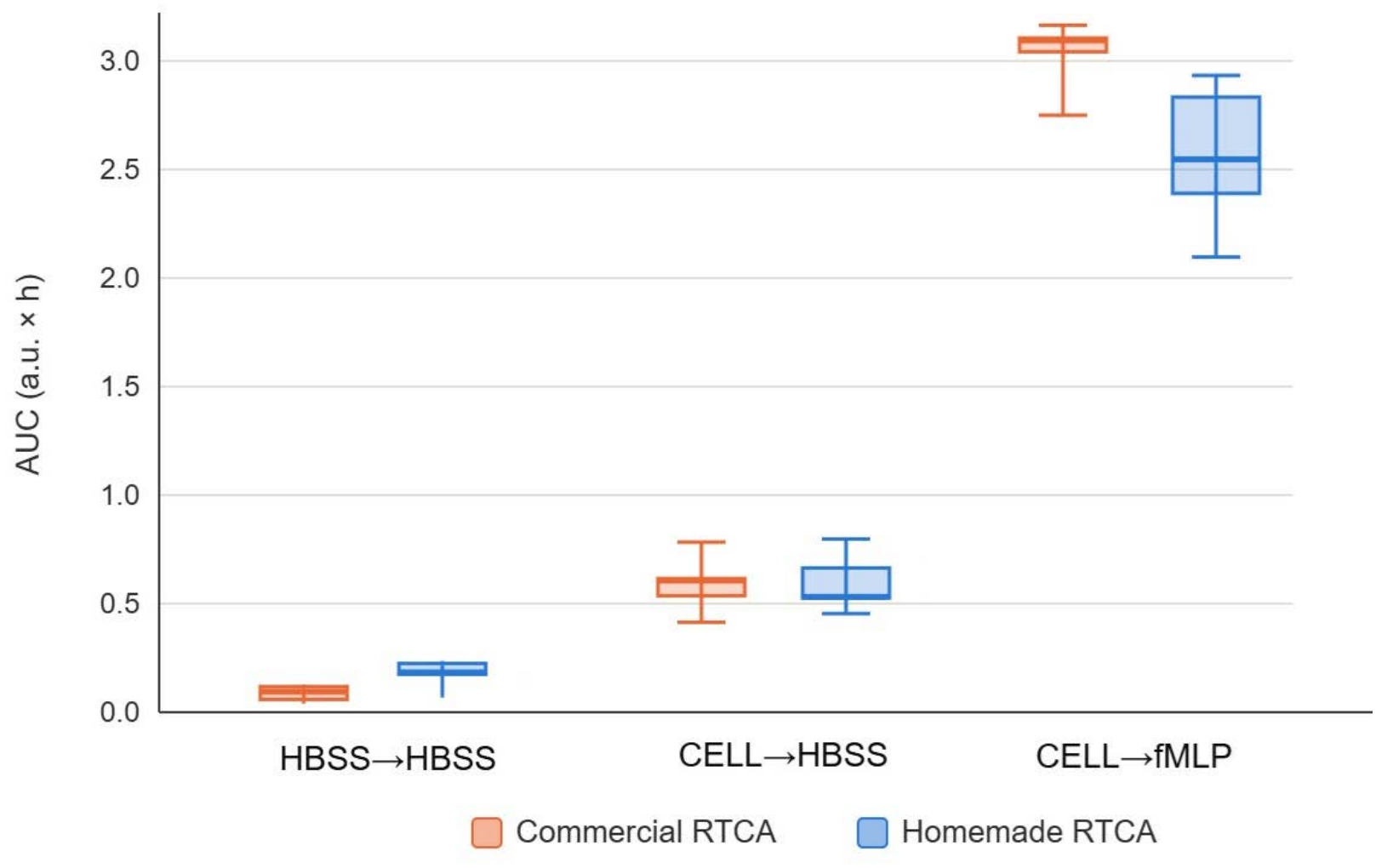
Area Under the Curve (AUC) of Cell Index evolution for the three experimental conditions, based on five technical replicates per condition. Red boxes represent measurements obtained with the commercial RTCA DP system, while blue boxes correspond to the homemade RTCA DP. From left to right: blank condition (HBSS→HBSS), negative control (cells→HBSS), and positive control (cells→fMLP).

Platform outputs were compared within each condition by unpaired two-tailed Student’s *t*-test. In the CELL→HBSS condition, there was no significant AUC difference between the commercial and homemade RTCA (0.592*±*0.134 vs. 0.595*±*0.136; *t*_8_ = −0.04, *p* = 0.967). Under fMLP stimulation, the commercial RTCA yielded a higher AUC than the homemade system (3.032 *±* 0.163 vs. 2.560 *±* 0.338; *t*_8_ = 2.81, *p* = 0.023), with lower well-to-well variability. HBSS→HBSS wells also differed between platforms (0.088 *±* 0.038 vs. 0.177 *±* 0.066; *t*_8_ = −2.62, *p* = 0.031), although this absolute difference was negligible relative to the fMLP-induced signal.

Welch’s *t*-test yielded the same conclusions (*p* = 0.967, 0.038 and 0.032, respectively), and none of the differences remained significant after Bonferroni correction for three comparisons (*α* = 0.017). In practical terms, both devices detected the same qualitative biological response: neutrophils exhibited low migration in the absence of a chemoattractant and migrate robustly toward fMLP, and the homemade system detects this response clearly, differing from the commercial instrument mainly in signal magnitude and well-to-well consistency rather than in the overall behavior of the cells. Because the validation experiment was performed using neutrophils from a single donor, the statistical comparisons characterize technical variability and instrument performance under the conditions tested, rather than biological variability across individuals.

With an estimated hardware fabrication cost of less than US$100, the platform represents a low-cost alternative suitable for laboratories lacking access to commercial instruments. By enabling real-time migration measurements using standard CIM-Plates and open hardware architecture, this system broadens experimental accessibility in inflammation and immunology research. Beyond cost reduction, the open and modular architecture allows researchers to modify the hardware geometry, acquisition protocols, and data processing procedures to accommodate experimental configurations that may be incompatible with commercial RTCA systems. Potential applications include integration with customized experimental chambers and clinostat-based platforms for simulated microgravity studies, although such adaptations remain to be experimentally validated.

## Limitations

The CIM-Plate 16 contains sixteen wells, and every four wells share the same return path. Conceptually, the measurement system can be divided into four identical subsystems that operate in parallel. In the hardware developed in this work, however, these subsystems were not implemented as a cost-reduction strategy. As a result, the wells are read sequentially, one at a time. Consequently, the time required to measure the impedance of an entire plate is longer than that of the commercial Agilent xCELLigence RTCA DP system. Agilent states that a full reading cycle is completed in a few seconds [12], whereas the device developed here requires nearly two minutes. Moreover, the commercial system can read three plates simultaneously, while the design presented here is intended to read only a single plate.

Although the calibration procedure reduces systematic errors associated with component tolerances and temperature drift, a noise level is still present in the measurements. Its impact is more evident in conditions with low migration, where the absolute variation in impedance is small and the Cell Index values approach zero. In these cases, small fluctuations in the measured impedance can contribute disproportionately to the variability of the curves and to the spread of AUC values between replicates. The instrument does not incorporate active temperature control or protection against high humidity and is therefore not intended for operation inside humidified incubators. Temperature variations may influence both the electronic measurements and cellular behavior during an assay. Although the CIM-Plate is physically separated from most electronic components, the extent of heat transfer from the instrument to the plate has not been experimentally evaluated. Consequently, assays should be performed under appropriately controlled environmental conditions.

In future developments, an important goal is to further reduce noise levels without increasing overall hardware cost. This may be achieved by revisiting the electronic design, refining PCB layout strategies and by implementing shielding solutions using low-cost conductive materials. On the software side, implementing curve-smoothing routines could improve signal clarity.

## Ethics statements

Blood collection strictly followed the ethical guidelines set by the institutional review board at the University of Brasilia (process 13364819.0.0000.5558), and samples were identified by codes to ensure donor anonymity. The cells were obtained from a healthy male donor aged 18–35 who signed the informed consent and met the following eligibility criteria: no smoking or vaping, no chronic health conditions, and no history of inflammatory conditions in the last 14 days.

## CRediT author statement

**Rabelo, G.V.R**.: Conceptualization, Methodology, Software, Formal analysis, Writing - Original Draft. **Takaya, R**.: Validation, Investigation, Resources, Writing - Review & Editing, Visualization. **Fontes, W**.: Conceptualization, Validation, Writing - Review & Editing, Supervision, Funding acquisition.

